# Pre-eclampsia is characterized by a B cell-centric immune dysregulation suggesting autoantibody production

**DOI:** 10.64898/2026.12.17.774689

**Authors:** Aisiri Veerabhadrappa, Anum Minhas, Thorsten M. Leucker, Efthymios Ziogos, Luigi Adamo, Allison G. Hays

**Affiliations:** Division of Cardiology, Department of Medicine, The Johns Hopkins University School of Medicine, Baltimore, Maryland, United States

**Keywords:** pre-eclampsia, postpartum, CITE-seq, B cells, plasma cells, immunoglobulin, single-cell RNA sequencing

## Abstract

Using cellular indexing of transcriptomes and epitopes by sequencing (CITE-seq), we performed comprehensive single-cell immunophenotyping of peripheral blood mononuclear cells from postpartum women with and without a history of pre-eclampsia, to characterize cell surface protein expression and transcriptional profiles. Although the relative proportions of major circulating immune cell populations did not differ significantly between groups, we observed important differences in key immune regulatory pathways. Women with prior pre-eclampsia demonstrated reduced signaling through immune inhibitory pathways and increased signaling through immune activating pathways. We observed major dysregulation at the gene expression level in B cells. Further analysis of B cell subsets revealed a lower frequency of circulating plasma cells and downregulation of several genes within this population, raising the possibility of clonal expansion with reduction of gene expression diversity. These findings are consistent with animal model studies suggesting a role for pathogenic autoantibodies in pre-eclampsia. Similar findings have been reported in systemic sclerosis, in which autoantibody production has been associated with a reduction in circulating plasma cells. Our findings suggest that alterations in B cell function persist beyond pregnancy in women with pre-eclampsia and may contribute to their increased cardiovascular risk. Further studies examining B cell phenotypes, clonal diversity, and autoantibody production are needed to determine whether these immune abnormalities contribute to persistent vascular dysfunction and the subsequent development of cardiovascular disease.

## Introduction

Pre-eclampsia is defined by new-onset hypertension after 20 weeks of gestation together with proteinuria or other signs of end-organ dysfunction. It complicates 2–8% of pregnancies worldwide and remains one of the leading causes of maternal and perinatal mortality [1]. Despite its prevalence, delivery remains the only definitive treatment; however, the mechanisms underlying the maternal syndrome remain incompletely understood.

Growing evidence suggests that B cells may play an important role in the pathogenesis of pre-eclampsia. In the reduced uterine perfusion pressure (RUPP) rat, placental ischemia is accompanied by agonistic autoantibodies against the angiotensin II type 1 receptor (AT1-AA) [2]. Depleting B cells with rituximab in this model lowers blood pressure and AT1-AA [3], and a more recent study showed that maternal rituximab normalizes maternal blood pressure as well as AT1-AA in the offspring [4]. However, studies characterizing B cell abnormalities in women with pre-eclampsia remain limited. Using flow cytometry, Liao and colleagues reported higher frequencies of CD27⁺CD38⁺ plasma cell precursors and CD27⁺CD38⁻ memory B cells in women with pre-eclampsia during pregnancy, with no significant differences in CD27⁻CD38⁺ plasma cells. They also observed an increase in antibody-producing cells following ex vivo culture [5]. Single-cell RNA sequencing of blood from three women with early-onset pre-eclampsia and two controls described excessive activation of B cells, monocytes and NK cells during pregnancy, with B cell activation persisting after delivery [6]. In a separate cohort sampled during pregnancy, transcriptional changes were seen mainly in early-onset disease, whereas late-onset disease differed mostly at the protein level [7]. To our knowledge, no study has simultaneously characterized cell surface protein expression and transcriptional profiles in circulating B cells during the postpartum period following pre-eclampsia.

This approach is particularly useful for studying B cells because B cell subsets vary considerably in both their relative abundance and the amount of immunoglobulin transcripts they express. Analyzing B cells as a single population makes it difficult to distinguish changes in gene expression within individual subsets from changes in the proportions of these subsets. Cellular indexing of transcriptomes and epitopes by sequencing (CITE-seq) measures surface proteins and the transcriptome in the same cell [8], allowing B cell subsets to be identified by their surface markers independently of the genes being studied.

We hypothesized that pre-eclampsia is an immune-mediated disease and that multimodal single-cell analysis of circulating immune cells would give insight into its pathogenesis. We profiled blood collected 3–7 months after delivery from women with and without pre-eclampsia, assigned cell identity from surface protein, and resolved the B cell compartment into seven subsets.

## Materials and Methods

### Study participants

We studied 19 women, including 11 with a history of pre-eclampsia and 8 controls with pregnancies uncomplicated by pre-eclampsia. Blood was drawn at a postpartum study visit 3–7 months after delivery. Clinical characteristics are summarized in Table 1. All women with pre-eclampsia delivered at 37–40 weeks of gestation; controls delivered at 36–40 weeks. No participant had HELLP syndrome. One control had chronic hypertension, as did one woman with pre-eclampsia (superimposed pre-eclampsia). Four women with pre-eclampsia were taking nifedipine at the time of the study visit. Gestational age at diagnosis was not available. The study was approved by the Johns Hopkins Medicine Institutional Review Board (IRB00219658), and all participants gave written informed consent.

### Sample processing and library preparation

Blood was diluted in PBS, layered over Lymphoprep and centrifuged at 400 × g for 40 minutes at room temperature with the brake off. Mononuclear cells were collected from the interphase, washed twice in PBS, counted and cryopreserved. Thawed cells were stained with the TotalSeq-C Human Universal Cocktail v2 (BioLegend, 399910), which contains 180 surface antibodies and 4 isotype controls, together with hashtag antibodies for sample multiplexing. Libraries were prepared with 10x Genomics Chromium GEM-X Single Cell 5′ v3 chemistry.

Samples were run in two batches. A pilot batch occupied one GEM well, and a main batch of 16 participants was split across four GEM wells of four. Three pilot participants were carried into the analysis. One participant was sequenced in both batches, and we kept only her main-batch library. Samples were assigned to wells in the order they were submitted rather than at random, which left the wells unbalanced by group, so GEM well was examined as a covariate (see below).

Reads were aligned to the GRCh38-2024-A reference and counted with Cell Ranger multi (v10). Gene expression libraries were sequenced to roughly 20,000–32,000 mean reads per cell and antibody libraries to roughly 11,000–21,000, based on the Cell Ranger summaries for the pilot well and two of the main-batch wells. Participants were demultiplexed by hashtag, and counts were taken from the per-sample filtered matrices, which exclude multiplets containing more than one participant. Figure 1 summarizes the design and analysis.

**Figure 1.**
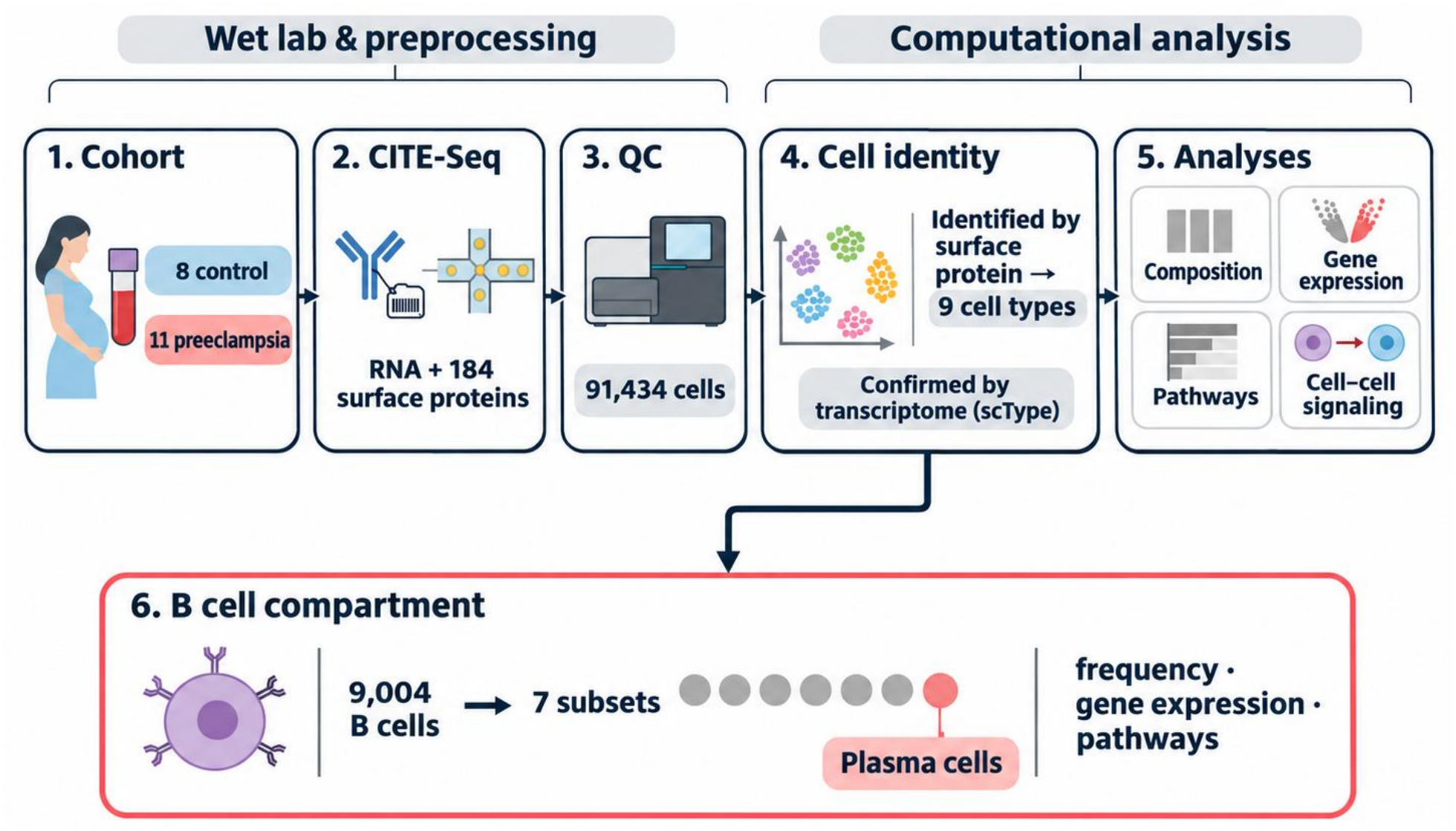
Study design and analysis workflow. Blood was collected 3–7 months after delivery from 19 women (8 controls, 11 with preeclampsia). Peripheral blood mononuclear cells were profiled by CITE-Seq for RNA and 184 surface proteins (10x Genomics 5′ chemistry; TotalSeq-C panel of 180 surface antibodies and 4 isotype controls, with hashtag multiplexing) across five GEM wells. After quality control, 91,434 cells were retained. Cell identity was assigned from surface protein (29 clusters collapsed to nine cell types) and confirmed by transcriptome-based annotation (scType). Composition, pseudobulk differential expression, pathway enrichment and cell–cell communication were analyzed, and 9,004 B cells were reclustered on surface protein into seven subsets.

### Quality control and normalization

Cells with 200–6,000 detected genes and fewer than 7.5% mitochondrial reads were retained for analysis (Supplementary Figure S1). RNA was normalized with SCTransform [9] in Seurat v5 [10], and antibody-derived tags (ADTs) by centered log-ratio transformation across cells. We did not run a computational doublet-detection algorithm. Hashtag demultiplexing removes doublets containing two participants but not those from a single participant. Hashtag features were excluded from dimensionality reduction and clustering to ensure that cell populations were defined by biological phenotype rather than sample identity.

### Antibody panel validation

For each antibody we calculated the dynamic range (maximum minus minimum normalized value) and the percentage of positive cells. Antibodies were classified as strong (dynamic range >2 and 10–90% positive cells), moderate (dynamic range >1 and >5% positive cells, not meeting strong criteria), or weak (all remaining antibodies). Canonical lineage markers were also visualized using biaxial plots analogous to those used in conventional flow cytometry.

### Cell type assignment

Principal components were computed on the antibody panel, a shared nearest-neighbor graph was built, and Louvain clustering at resolution 0.6 gave 29 clusters. Clusters were consolidated into nine major cell populations based on canonical marker expression, with classical and non-classical monocytes classified separately. Two clusters had mixed or low expression profiles; rather than force them into a lineage, we left them unassigned. scType [11] was run on the transcriptome separately and used only to check concordance, never to assign labels (Supplementary Figure S2). We also evaluated Harmony [12] integration to account for potential batch effects across GEM wells. As integration did not change the embedding structure or differential expression results (Supplementary Figure S3), subsequent analyses were performed without batch correction.

### B cell subclustering

B cells were reclustered using surface protein expression alone, following the same approach. Of the ten subclusters, four shared a uniform naive phenotype and were merged into a single population. The CD9-high naive B cell cluster was retained as a distinct population, along with the IgM memory/marginal zone-like, switched memory, CD5⁺ B1-like, CD21-low atypical B cell, and plasma cell clusters. Plasma cells were CD27⁺CD38⁺CD138⁺CD20⁻.

### Differential expression

Counts were summed to pseudobulk profiles per participant and cell type and modeled with DESeq2 [13]. Working at the level of the participant matters here; tests that treat each cell as a replicate and ignore variation between individuals produce large numbers of false discoveries [14]. We fitted an uncorrected model (∼ condition) and an adjusted model (∼ age + BMI + condition, with age and BMI centered and scaled), and report the adjusted model unless we say otherwise.

For B cell subsets, a participant was included only if she contributed at least three cells to that subset, and a subset was tested only if at least four participants per group qualified. Because these cell numbers are small, we report results at adjusted p < 0.05 with |log₂ fold change| ≥ 0.5 and also at unadjusted p < 0.05.

We ran three sensitivity analyses. First, GEM well was added to the model. Second, because immunoglobulin transcripts dominate plasma cell libraries, plasma cell size factors were recomputed from non-immunoglobulin genes only, in the age- and BMI-adjusted model. This analysis included all participants with at least one plasma cell and genes detected in at least eight participants. Results were unchanged when DESeq2 outlier replacement was disabled. Third, immunoglobulin variable (V) segment usage was characterized for each participant by calculating the proportion of V segment reads attributable to the most abundant segment and the number of segments accounting for more than 1% of total V segment reads.

### Pathway enrichment

Over-representation analysis was run with clusterProfiler [15] against GO Biological Process and KEGG, with Benjamini–Hochberg correction. For the nine populations we used strict (FDR < 0.05) and relaxed (nominal p < 0.05) gene sets; for B cell subsets, genes at nominal p < 0.05 with no fold-change filter. KEGG Human Diseases terms were dropped, and any term sharing more than 65% of its genes with a more significant term was removed as redundant. Because over-representation analysis does not establish the direction of pathway activity, enriched pathways were described as dysregulated rather than upregulated or downregulated.

Four enrichment results were excluded because of technical or analytical limitations. Plasmacytoid dendritic cells returned terms made up entirely of ribosomal protein genes, from about 23 cells per participant, a setting in which ambient RNA and sequencing depth dominate [14, 16]. CD4 T cells returned terms at the strict threshold that traced back to two genes mapping to a nested chain of parent terms. In γδ T and CD8 T cells, a single enriched term was identified in each population at the relaxed significance threshold, but neither finding was robust between model specifications.

### Cell–cell communication

CellChat v2 [17, 18] was run for each group with CellChatDB.human, triMean summarization and a minimum of 10 cells per population, and the two networks were compared by permutation. Because the permutation procedure treats individual cells as independent observations without accounting for participant-level variability, results were interpreted on the basis of effect sizes instead of statistical significance.

### Statistics and software

Population and subset frequencies were compared per participant with the Wilcoxon rank-sum test and Benjamini–Hochberg correction. Clinical variables were compared with the Mann–Whitney test or Fisher’s exact test. Analyses were done in R 4.3.0 with Seurat 5.3.0, SeuratObject 5.2.0, sctransform 0.4.2, DESeq2 1.42.0, clusterProfiler 4.10.0, org.Hs.eg.db 3.18.0, CellChat 2.2.0.9001, harmony 2.0.5 and ggplot2 4.0.3.

## Results

### Cohort and antibody panel

We profiled 91,434 peripheral blood mononuclear cells from 19 women 3–7 months after delivery (Table 1). The two groups were similar in maternal age, BMI and gestational age at delivery (all p ≥ 0.60). Nulliparity was more frequent among women with pre-eclampsia (82% versus 38%, p = 0.07), consistent with its established role as a risk factor [1].

**Table 1.** Clinical characteristics of the study cohort.

| **Characteristic** | **Control (n = 8)** | **Pre-eclampsia (n = 11)** | **p** |
|---|---|---|---|
| Maternal age at delivery, years | 32.6 ± 3.2 | 32.5 ± 5.6 | 0.97 |
| BMI, kg/m<sup>2</sup> | 27.8 ± 6.4 | 29.2 ± 6.2 | 0.60 |
| Gestational age at delivery, weeks | 38.4 ± 1.5 | 38.6 ± 1.1 | 0.80 |
| Parity, median (range) | 2 (1–3) | 1 (1–2) | 0.05 |
| First delivery, n (%) | 3 (38) | 9 (82) | 0.07 |
| Cesarean delivery, n (%) | 4 (50) | 7 (64) | 0.66 |
| Chronic hypertension, n (%) | 1 (12) | 1 (9) | 1.00 |
| Pre-gestational diabetes, n (%) | 0 (0) | 1 (9) | 1.00 |
| Nifedipine at study visit, n (%) | 0 (0) | 4 (36) | 0.10 |

Continuous variables are mean ± SD (Mann–Whitney test); categorical variables are n (%) (Fisher’s exact test). Parity includes the index delivery. No participant had gestational diabetes or HELLP syndrome. Samples were collected 3–7 months after delivery.

Of the 184 antibodies in the panel, 28 showed strong and 152 moderate signal. The four classed as weak were the four isotype controls, indicating that every target-specific antibody generated usable signal (Figure 2). On biaxial plots, lineage markers separated as expected from conventional flow cytometry: CD3 against CD19 separated T from B cells, CD4 and CD8 were mutually exclusive, and CD14 against CD16 separated the monocyte subsets.

**Figure 2.**
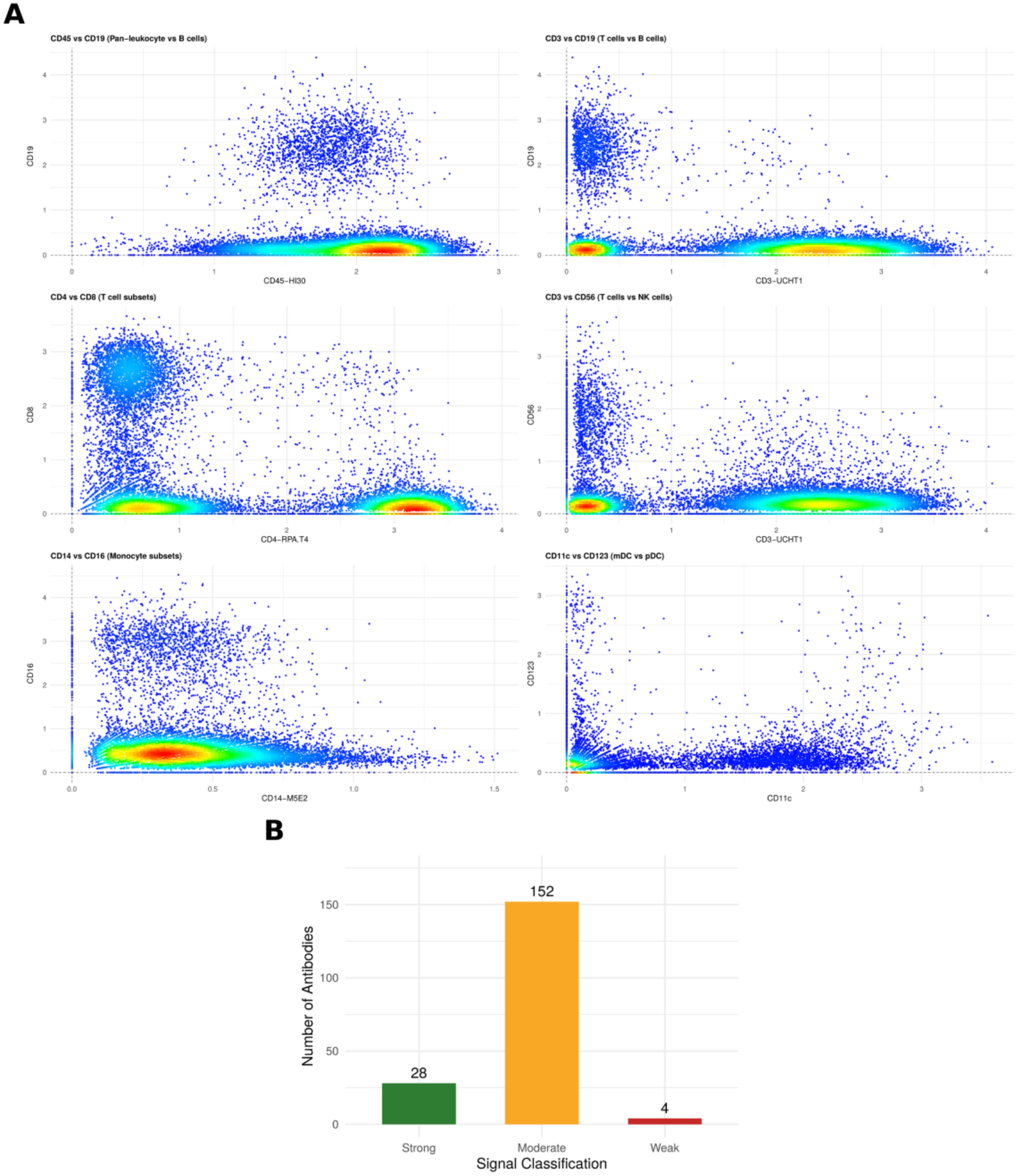
The antibody panel resolves canonical immune lineages, and every targeting antibody gives usable signal. (A) Flow-cytometry-style biaxial plots of centered log-ratio-normalized ADT expression for six canonical marker pairs. (B) Classification of the 184 antibodies by dynamic range and percentage of positive cells. The four weak antibodies are the isotype controls.

### Surface protein defines nine major populations

Clustering based on surface protein expression identified 29 clusters, which were consolidated into nine major immune cell populations: CD4 T cells (37,339), classical monocytes (11,268), CD8 T cells (9,527), B cells (9,004), NK cells (7,239), non-classical monocytes (3,622), γδ T cells (2,149), CD8 NKT cells (2,008) and plasmacytoid dendritic cells (436). The remaining 8,842 cells were left unassigned (Figure 3A, Table 2). Each population carried its expected markers (Figure 3B), and transcriptome-based annotation agreed with the protein-based labels (Supplementary Figure S2).

**Table 2.** Cells per population.

| **Population** | **Cells** | **Population** | **Cells** |
|---|---|---|---|
| CD4 T | 37,339 | Non-classical monocyte | 3,622 |
| Classical monocyte | 11,268 | γδ T | 2,149 |
| CD8 T | 9,527 | CD8 NKT | 2,008 |
| B cell | 9,004 | Plasmacytoid dendritic cell | 436 |
| NK | 7,239 | Unassigned | 8,842 |

Total 91,434 cells after quality control.

**Figure 3.**
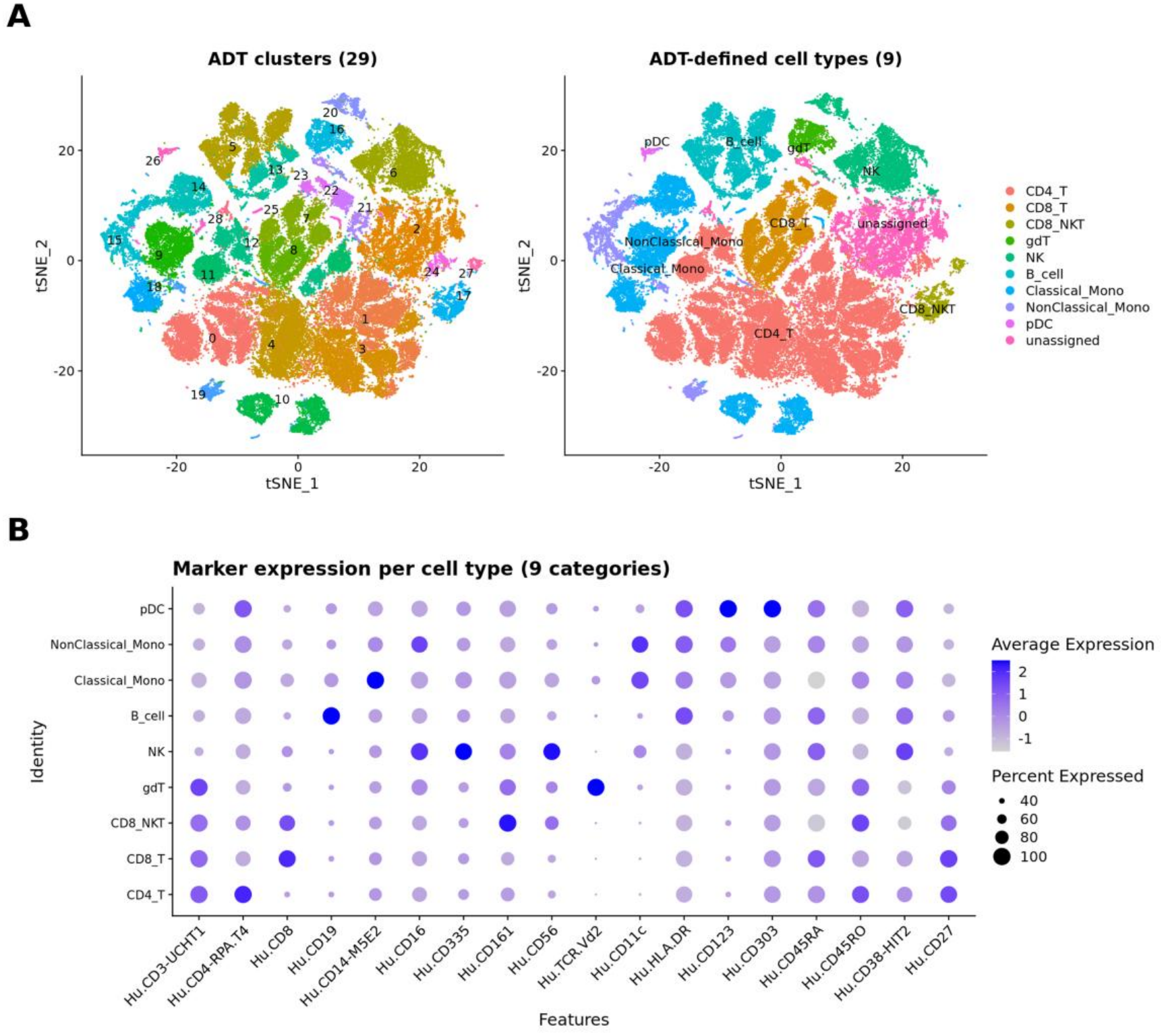
Surface protein defines nine major circulating immune populations. (A) t-SNE of 91,434 cells computed on ADT principal components, colored by the 29 Louvain clusters (left) and by the nine populations they were collapsed into (right). (B) Canonical surface markers across populations. Dot size shows the fraction of cells expressing the marker; color shows scaled average expression.

### The composition of major populations does not differ

No population differed in abundance after correction (Figure 4). γδ T cells were modestly lower after pre-eclampsia (log₂ fold change −1.24, nominal p = 0.043) and NK cells modestly higher (+0.46, p = 0.075), but neither difference remained significant after correction (adjusted p = 0.34). Because cellular composition was similar between groups, transcriptional differences within each population were examined next.

**Figure 4.**
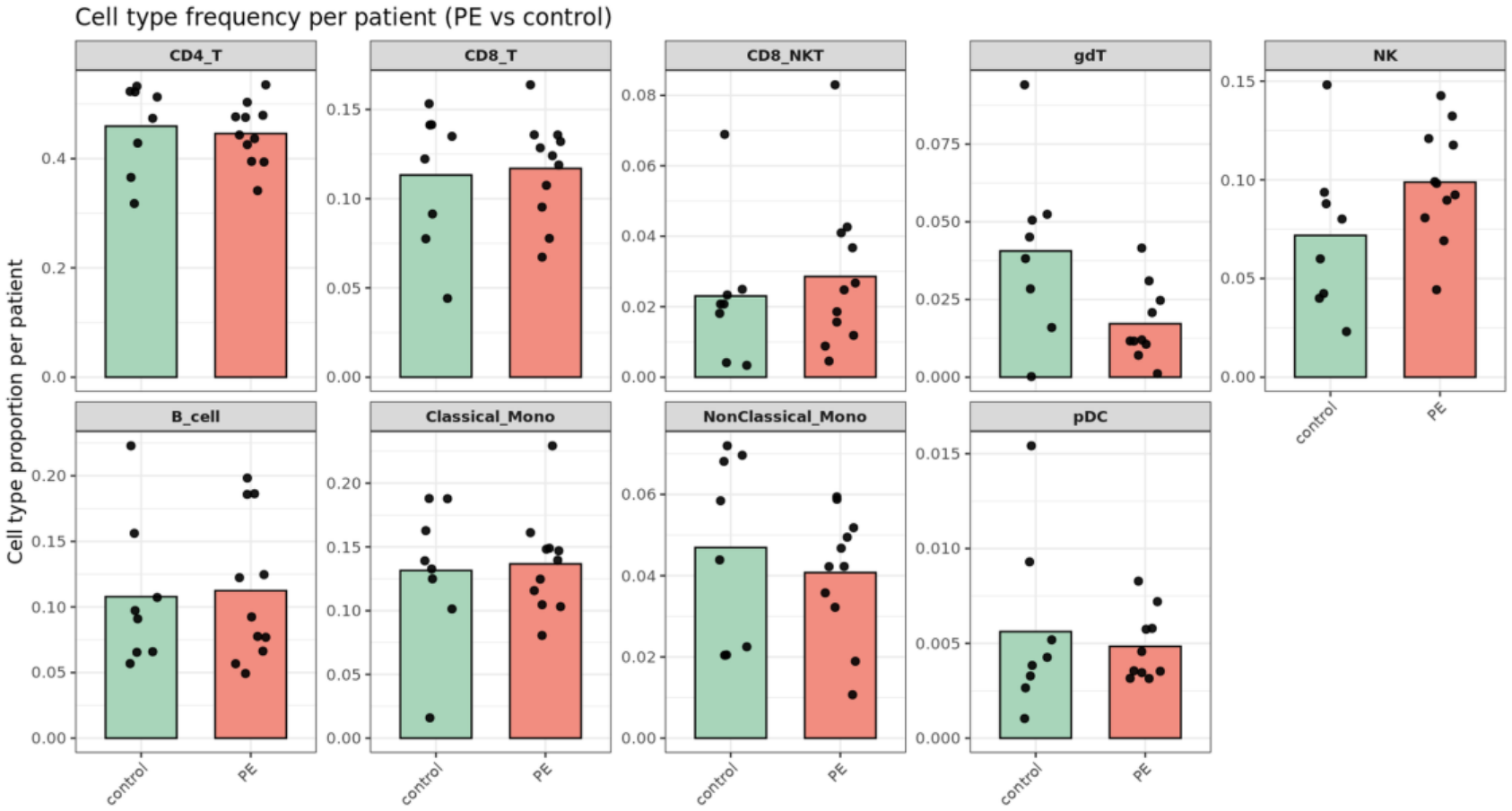
Pre-eclampsia is not characterized by changes in the abundance of the major circulating immune populations. Proportion of each population in each participant (points), with group means (bars). No population differs after Benjamini–Hochberg correction.

**Table 3.** Differentially expressed genes and enriched pathways by population.

| **Population** | **Genes tested** | **FDR < 0.05** | **GO:BP** | **KEGG** | **p < 0.05** | **GO:BP** | **KEGG** |
|---|---|---|---|---|---|---|---|
| B cell | 12,534 | 288 | 21 | 3 | 1,561 | 32 | 4 |
| CD4 T | 15,300 | 5 | excl. | 0 | 929 | 0 | 0 |
| γδ T | 9,182 | 4 | 0 | 0 | 409 | excl. | 0 |
| CD8 T | 12,158 | 3 | 0 | 0 | 539 | 0 | 0 |
| Classical monocyte | 14,261 | 2 | 0 | 0 | 729 | 0 | 0 |
| NK | 11,562 | 0 | 0 | 0 | 696 | 0 | 0 |
| Non-classical monocyte | 11,964 | 0 | 0 | 0 | 352 | 0 | 7 |
| pDC | 6,724 | 0 | 0 | 0 | 319 | excl. | 0 |
| CD8 NKT | 9,046 | 0 | 0 | 0 | 281 | 0 | 0 |

Adjusted model (~ age + BMI + condition). Columns 3–5 use the strict threshold and columns 6–8 the relaxed threshold. Pathway counts are after redundancy filtering. excl., excluded as technical (see Methods).

### Differential expression is concentrated in B cells

At FDR < 0.05, B cells carried 288 differentially expressed genes, 249 of them lower after pre-eclampsia. No other population had more than five (Table 3; Figure 5A; Supplementary Table S1). When GEM well was added to the model, 173 genes remained significant, 149 of which were among the 282 identified without it under the same gene filter. Because GEM well was partly confounded with group, part of this reduction is expected from reduced statistical power, and the full B cell gene list should be interpreted with this in mind.

**Figure 5.**
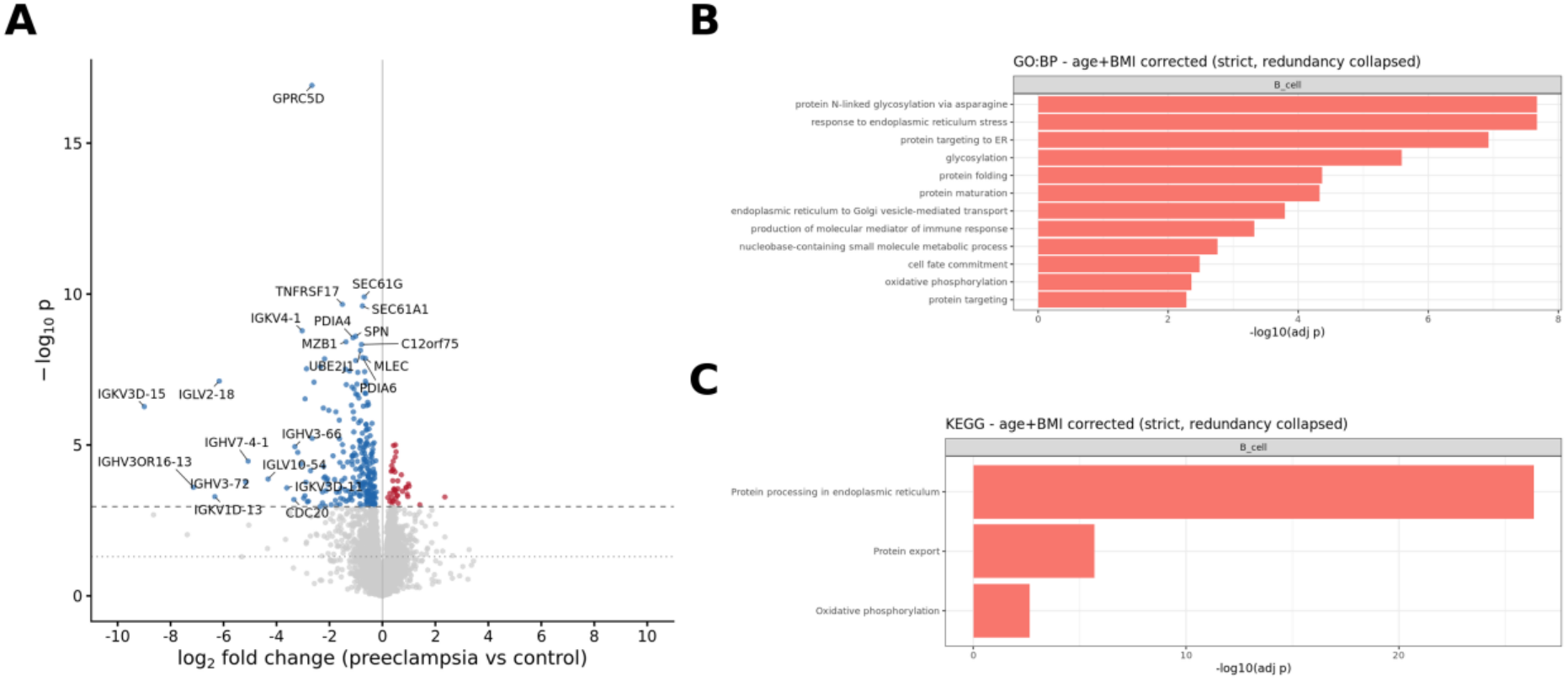
Pre-eclampsia is characterized by differential expression of multiple genes and several pathways in B cells. (A) DESeq2 pseudobulk results for 12,534 genes (∼ age + BMI + condition). Blue, lower after pre-eclampsia at FDR < 0.05; red, higher. Dashed line, FDR 0.05; dotted line, nominal p 0.05. (B) GO Biological Process and (C) KEGG terms at FDR < 0.05 after redundancy filtering.

Only B cells showed enrichment at the strict threshold. The strongest GO terms described the endoplasmic reticulum secretory pathway (N-linked glycosylation, response to ER stress, protein targeting to the ER and protein folding), along with production of molecular mediators of immune response (Figure 5B). In KEGG, protein processing in the endoplasmic reticulum accounted for 40 of 156 mapped genes (adjusted p = 4.6 × 10⁻²⁷), with protein export and oxidative phosphorylation also enriched (Figure 5C).

At the relaxed threshold (nominal p < 0.05), non-classical monocytes were the only population other than B cells with enriched terms, among them chemokine and Toll-like receptor signaling (Supplementary Figure S4). B cells returned 32 GO terms, including B cell receptor signaling, immunoglobulin-mediated immune response and B cell homeostasis.

A pooled comparison of 9,004 B cells, however, cannot distinguish altered expression within cells from a change in subset composition, and the predominance of immunoglobulin-related genes suggested a compositional contribution. The B cell compartment was therefore resolved into subsets based on surface protein expression.

### Surface protein resolves seven B cell subsets

Reclustering of B cells based on surface protein expression identified ten subclusters, which were consolidated into seven subsets: naive (5,481 cells), IgM memory/marginal zone-like (1,353), switched memory (1,232), B1-like CD5⁺ (369), naive CD9⁺ (211), CD21-low atypical (180) and plasma cells (178) (Figure 6A). Plasma cells expressed high levels of CD27, CD38 and CD138 and little to no CD20. The CD21-low subset had the highest CD11c and the lowest CD21 in the panel, consistent with the published phenotype of atypical memory B cells [19, 20] (Figure 6B). The B1-like label rests on CD5 alone, and whether humans have a true B1 equivalent is still debated [21], and both labels therefore describe surface phenotype rather than lineage.

**Figure 6.**
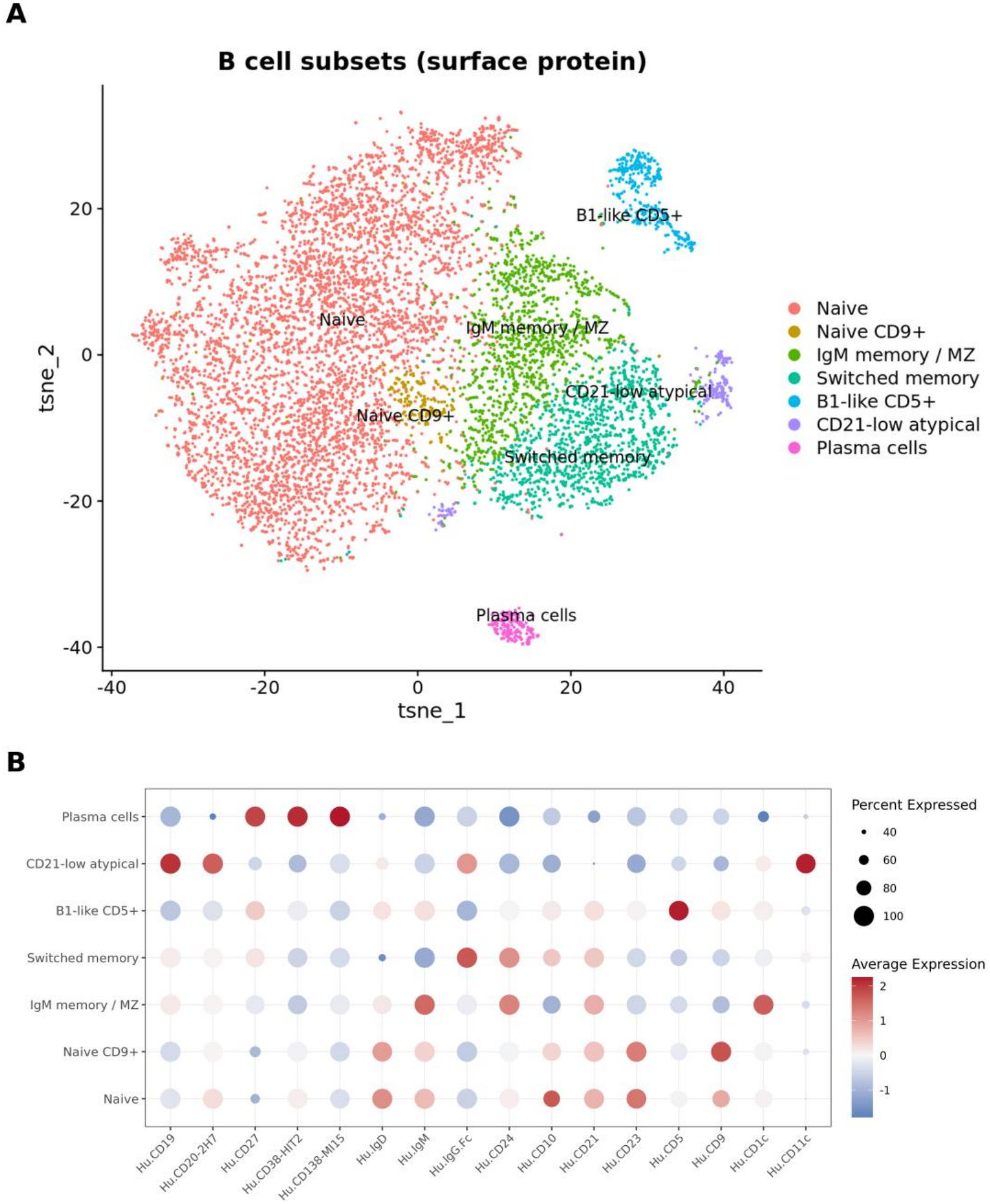
Surface protein resolves seven B cell subsets. (A) t-SNE of 9,004 B cells computed on ADT principal components, colored by subset. (B) Surface markers across subsets. Dot size shows the fraction of cells expressing the marker; color shows scaled average expression (blue, low; red, high).

### Circulating plasma cells are reduced after pre-eclampsia

Plasma cells were the only subset whose abundance differed between groups, accounting for 3.45% of B cells in controls and 1.00% after pre-eclampsia (Wilcoxon p = 1.1 × 10⁻⁴, FDR = 7.4 × 10⁻⁴; Figure 7, Table 4). The two groups showed minimal overlap: controls ranged from 1.90% to 6.31% and women with pre-eclampsia from 0.12% to 2.14%, with only one woman with pre-eclampsia inside the control range.

**Table 4.** B cell subset frequencies and within-subset differential expression.

| **Subset** | **Cells (C / PE)** | **Control %** | **PE %** | **p** | **FDR** | **n (C / PE)** | **Genes tested** | **FDR < 0.05, \|log<sub>2</sub>FC\| ≥ 0.5** | **p < 0.05** |
|---|---|---|---|---|---|---|---|---|---|
| Naive | 2,168 / 3,313 | 57.87 | 59.55 | 0.78 | 0.90 | 8 / 11 | 14,648 | 0 | 459 |
| IgM memory / MZ | 434 / 919 | 12.71 | 18.42 | 0.90 | 0.90 | 8 / 11 | 12,333 | 0 | 384 |
| Switched memory | 690 / 542 | 18.19 | 11.53 | 0.051 | 0.18 | 8 / 11 | 12,295 | 0 | 387 |
| B1-like CD5<sup>+</sup> | 125 / 244 | 3.49 | 4.73 | 0.11 | 0.18 | 8 / 11 | 11,330 | 0 | 368 |
| Naive CD9<sup>+</sup> | 69 / 142 | 1.83 | 2.59 | 0.13 | 0.18 | 7 / 9 | 8,349 | 0 | 218 |
| CD21-low atypical | 103 / 77 | 2.45 | 2.18 | 0.09 | 0.18 | 7 / 9 | 7,840 | 1 | 222 |
| Plasma cells | 134 / 44 | 3.45 | 1.00 | 1.1 × 10<sup>−4</sup> | 7.4 × 10<sup>−4</sup> | 8 / 7 | 10,460 | 9 | 290 |

C, control; PE, pre-eclampsia. Frequencies are per-participant means as % of B cells, compared by Wilcoxon test with Benjamini–Hochberg correction across the seven subsets. A participant contributed to a subset’s differential expression only with ≥ 3 cells; n is the number of participants who did; full results are in Supplementary Table S2.

**Figure 7.**
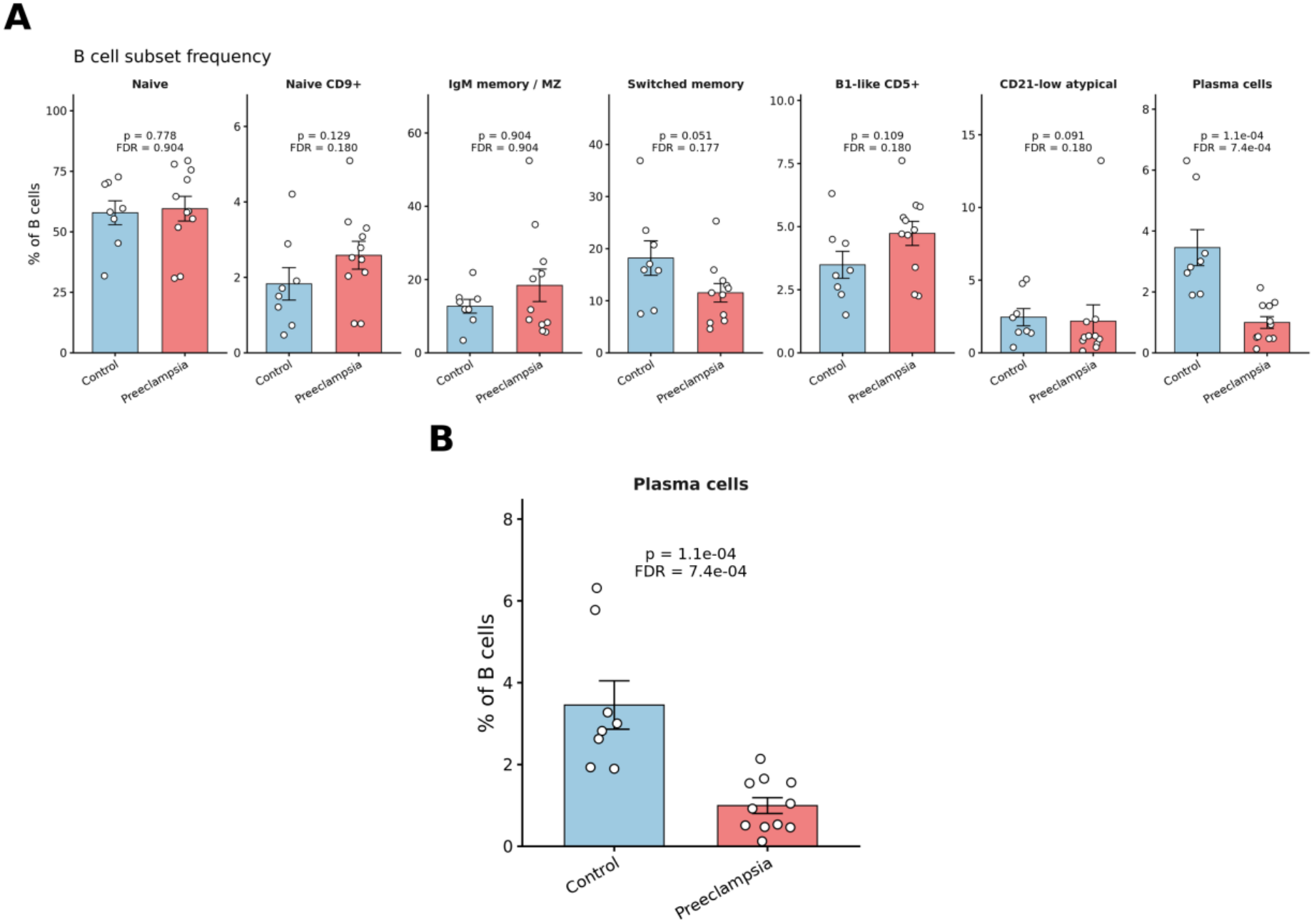
Circulating plasma cells are reduced in pre-eclampsia. (A) Frequency of each B cell subset as a percentage of each participant’s B cells (points), with group mean ± SE (bars). Wilcoxon p and FDR are shown per panel. (B) Plasma cells alone.

Because GEM wells were unbalanced by group, each well was also examined separately. In all five wells, every control had a higher plasma cell frequency than every woman with pre-eclampsia processed in the same well. In a linear model of log plasma cell proportion, adding GEM well moved the effect of pre-eclampsia only from −1.49 to −1.38 (p = 1.3 × 10⁻⁴ and 1.2 × 10⁻⁴). Switched memory cells were lower at nominal significance (p = 0.051) but did not remain significant after correction.

### Within plasma cells, only immunoglobulin variable genes differ

At FDR < 0.05 with |log₂FC| ≥ 0.5, differentially expressed genes were identified only in plasma cells and CD21-low atypical B cells (Table 4). In plasma cells, seven of the nine genes were immunoglobulin variable region genes, all lower after pre-eclampsia, and FOXP1 was the only gene with higher expression (Table 5). In CD21-low atypical B cells, the sole differentially expressed gene was IGHV3-23, an immunoglobulin variable region gene that also showed lower expression. Genes that define plasma cells and their secretory machinery (JCHAIN, XBP1, PRDM1, MZB1, TNFRSF17 and DERL3) were not differentially expressed.

**Table 5.**
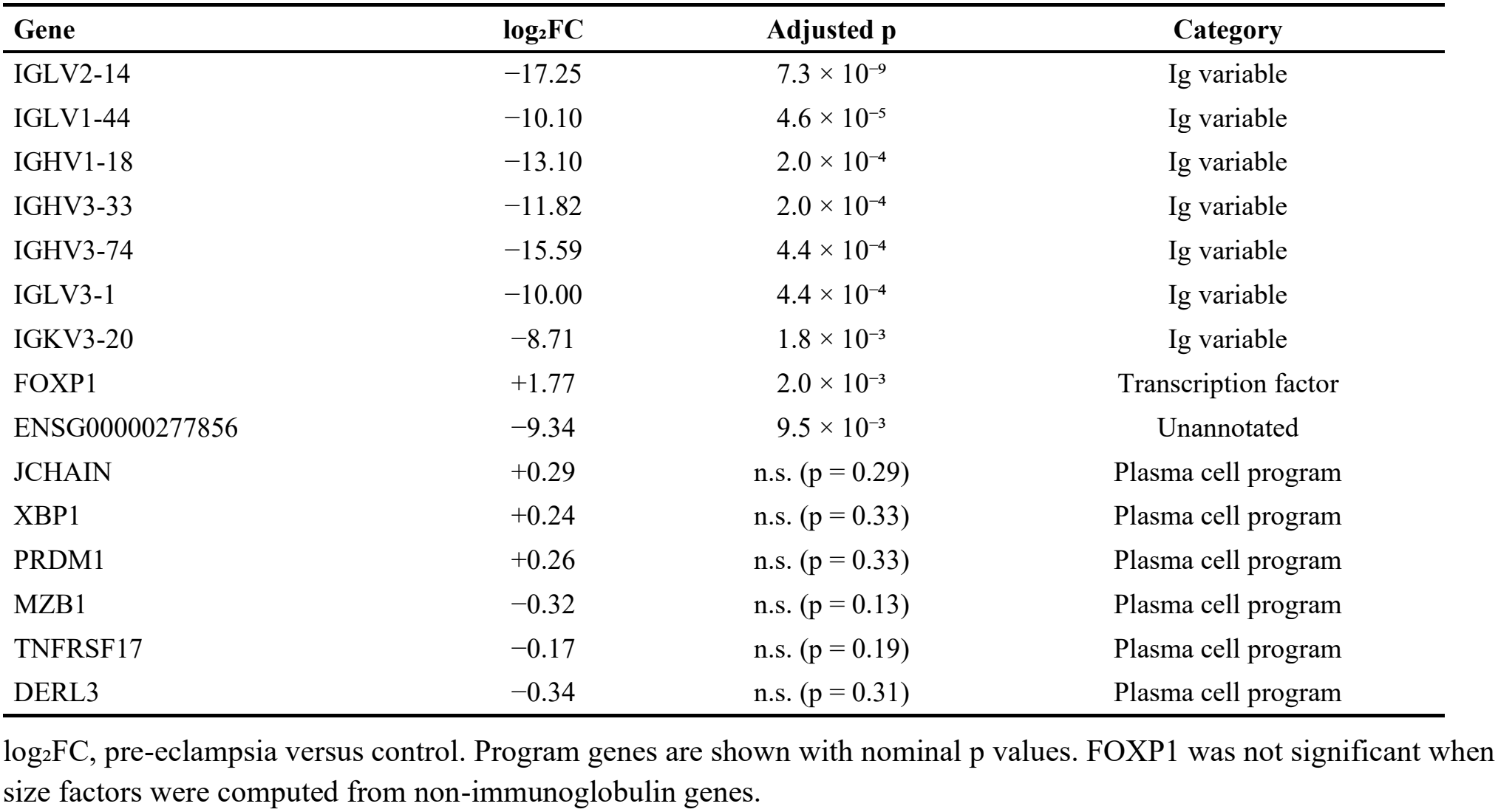
Differentially expressed genes in plasma cells, with plasma cell program genes for comparison.

After recalculating size factors using only non-immunoglobulin genes, three genes remained significantly differentially expressed (IGLV1-44, IGKV4-1, and IGKV3-20), all of which encoded immunoglobulin variable regions and exhibited lower expression in women with prior pre-eclampsia. No other genes, including FOXP1, reached statistical significance in this sensitivity analysis.

Per participant, the most abundant V segment accounted for 20–74% of V reads in women with pre-eclampsia and 13–24% in controls, indicating that a larger share of the variable gene signal in pre-eclampsia came from a single segment. Together with the downregulation of several variable genes, this is suggestive of clonal expansion with reduction of gene expression diversity. Women with pre-eclampsia also contributed fewer plasma cells than controls (1–11 versus 7–40 per participant; Supplementary Table S3), and the two women with pre-eclampsia whose cell numbers were comparable to controls (8 and 11 cells) fell within the control range, and this interpretation therefore requires direct confirmation.

### Pathway enrichment points to altered programs in five B cell subsets

At nominal p < 0.05, pathway enrichment returned terms in five subsets (Figure 8). In CD21-low atypical cells these concerned leukocyte proliferation, B cell apoptotic process and B cell receptor signaling. In B1-like cells they concerned cell–cell adhesion, immune effector process and cell migration. Plasma cells returned adaptive immune response and immunoglobulin production, both driven by the variable genes above. Naive CD9⁺ and IgM memory cells returned only transport and lipid localization terms, while naive and switched memory cells returned none, and no KEGG terms were enriched in any subset (Supplementary Table S4). These enrichments rest on small fold changes at a nominal threshold, and should be regarded as suggestive.

**Figure 8.**
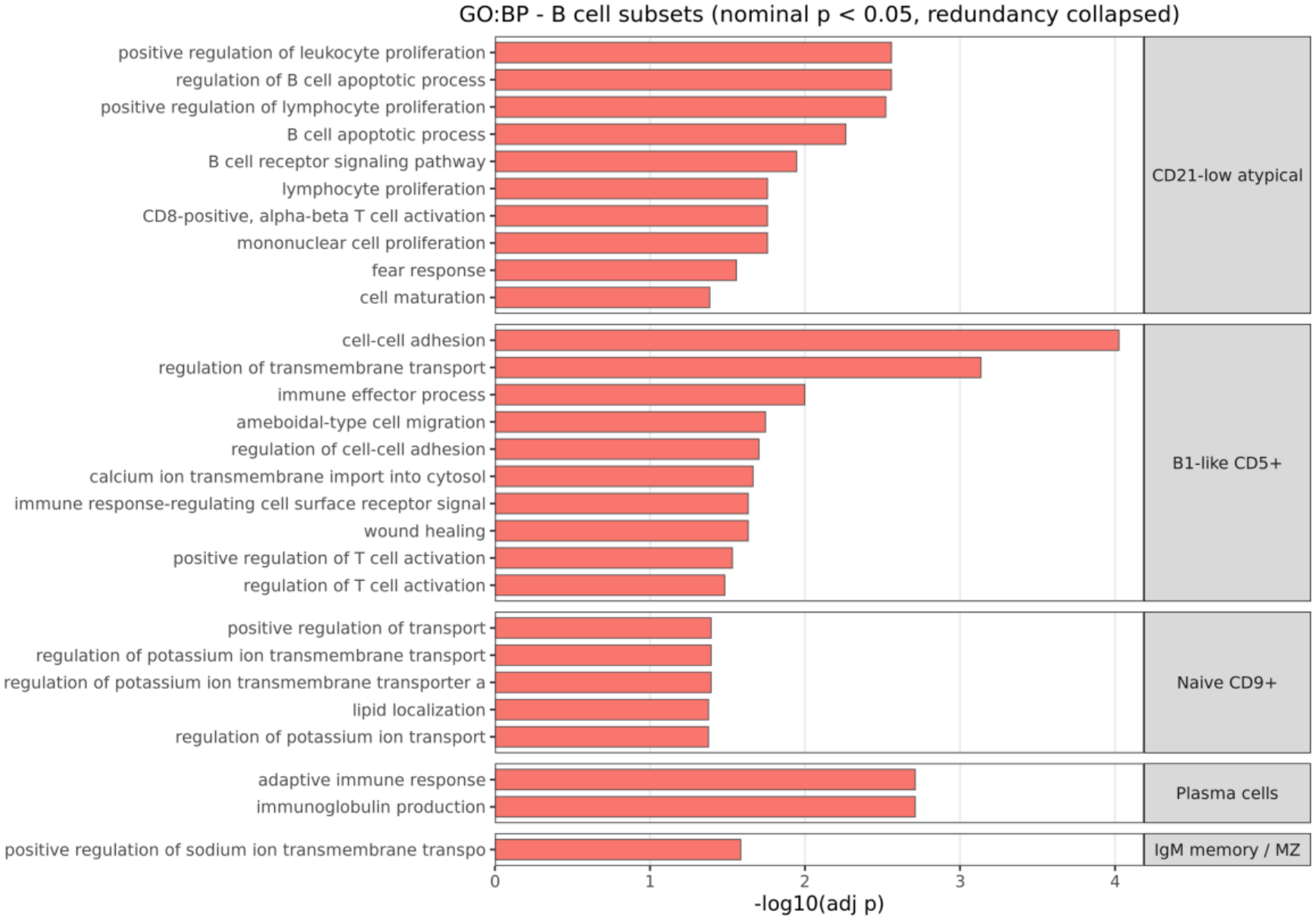
Pathway enrichment points to altered programs across B cell subsets. GO Biological Process terms enriched among genes at nominal p < 0.05 in each subset, after redundancy filtering, with up to ten terms per subset. Bar length reflects significance only.

### CellChat analysis shows reduced inhibitory and increased activating immune signaling

CellChat analysis of intercellular communication showed that overall inferred signaling was similar between groups, with 1,805 interactions in controls and 1,705 after pre-eclampsia and total interaction strengths of 88.0 and 92.2 (Figure 9A). What changed was the flow of information through key immune regulatory pathways. Signaling through immune inhibitory pathways was reduced: CD96, CD160 and LAIR1 all had lower relative information flow in pre-eclampsia (Figure 9B, Table 6). Signaling through immune activating pathways increased. Thrombospondin signaling appeared only after pre-eclampsia; THBS1 is a known activator of latent TGF-β [22]. TNF signaling rose, and experimental work has placed TNF-α upstream of hypertension in pregnancy [23]. BAFF signaling did not change.

**Table 6.** CellChat analysis: selected signaling pathways with a change in relative information flow.

| **Pathway** | **Control** | **Pre-eclampsia** | **Change** |
|---|---|---|---|
| CD96 | 0.040 | 0.000 | Absent after PE |
| CDH1 | 0.018 | 0.000 | Absent after PE |
| CD160 | 0.083 | 0.037 | −55% |
| LAIR1 | 0.147 | 0.100 | −32% |
| THBS | 0.000 | 0.062 | Present only after PE |
| TNF | 0.025 | 0.065 | +157% |
| RESISTIN | 0.061 | 0.091 | +49% |
| BAFF | 0.085 | 0.090 | Unchanged |

Values are CellChat v2 information flow, inferred from pooled cells per group without participant-level replication. The full ranking is in Supplementary Table S5.

**Figure 9.**
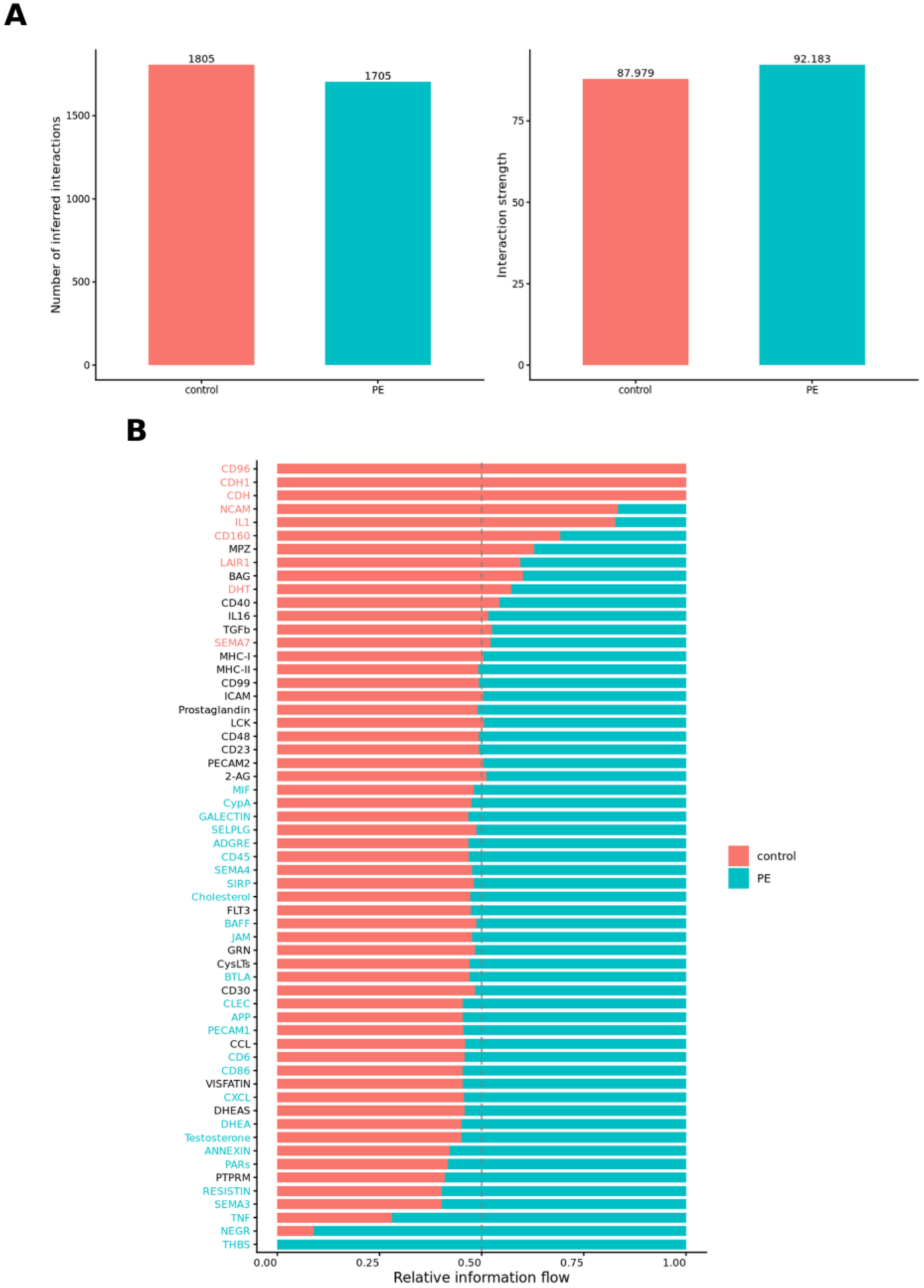
CellChat analysis of intercellular signaling shows reduced signaling through immune inhibitory pathways and increased signaling through immune activating pathways in pre-eclampsia. (A) Total number and strength of inferred interactions per group. (B) Relative information flow per signaling pathway. Pathway names are colored by the group in which CellChat’s test called them enriched (red, controls; blue, pre-eclampsia); this test treats cells as independent.

## Discussion

Deep immunophenotyping of postpartum blood shows that pre-eclampsia is characterized by a B cell-centric immune dysregulation. Although the relative abundance of major immune cell populations did not differ between groups, inferred cell–cell communication revealed reduced signaling through immune inhibitory pathways and increased signaling through immune activating pathways. At the gene expression level, the dysregulation was concentrated in B cells, which were the only population with enrichment at the strict threshold. Within the B cell compartment, circulating plasma cell abundance was reduced, a finding consistent across all GEM wells. Several immunoglobulin variable region genes exhibited lower expression, whereas genes associated with plasma cell identity and secretory function were preserved. This pattern is suggestive of clonal expansion with reduction of gene expression diversity.

Defining B cell subsets by surface protein expression was important for interpreting these findings, as some of the transcriptional differences observed in the overall B cell population may reflect differences in plasma cell numbers. When all B cells are pooled, 288 genes separate the groups and the leading pathway terms describe protein secretion. Once the compartment is split, a large part of that signal is explained by the variable genes and by the difference in plasma cell numbers. Plasma cells are a small fraction of B cells but carry a disproportionate share of their immunoglobulin transcript. A change in how many there are therefore shows up as an expression difference in pooled data, even though no individual cell has changed. This is an important consideration when interpreting differential expression analyses of heterogeneous cell populations.

Our findings are consistent with evidence from animal model studies suggesting that pre-eclampsia is an autoantibody-mediated disease. In the RUPP rat, placental ischemia is accompanied by agonistic autoantibodies against the angiotensin II type 1 receptor [2]. B cell depletion in this model reduces both blood pressure and circulating autoantibody levels, supporting a role for B cells in the pathogenesis of pre-eclampsia [3, 4].

Our results differ from those of Liao and colleagues, who reported more CD27⁺CD38⁺ plasma cell precursors in pre-eclampsia and no change in CD27⁻CD38⁺ plasma cells [5]. Their gating did not include CD138, so neither population corresponds to the CD138⁺CD20⁻ plasma cells defined here, and their samples were taken during pregnancy rather than months later. Hu and colleagues found that B cell activation seen during pre-eclamptic pregnancy persisted after delivery [6], which fits with a B cell change that outlasts the pregnancy. Similarly, Bernier and colleagues examined immune profiles during pregnancy [7]. Differences in the timing of sample collection and immunophenotyping methods may therefore account for differences across studies.

We hypothesize that B cell-dependent, antibody-mediated immune mechanisms contribute to the pathogenesis of pre-eclampsia and may persist beyond delivery. An interesting parallel can be drawn with systemic sclerosis, where reduced circulating plasma cells have been described in the setting of disease-specific autoantibody production [24]. A similar process may occur in pre-eclampsia. Because our samples were drawn several months after delivery, when the placenta was no longer present, the reduction in circulating plasma cells raises the possibility of redistribution to vascular or other tissue compartments. Whether these cells contribute to persistent vascular dysfunction and increased cardiovascular risk after pre-eclampsia [25] warrants further investigation. Future studies incorporating B cell receptor sequencing, autoantibody profiling, and assessment of tissue-specific plasma cell populations will be important to test this hypothesis.

Several limitations should be considered. First, the study included a relatively small number of participants, and only 7 of the 11 women with prior pre-eclampsia contributed at least three plasma cells to the gene-level analysis, limiting statistical power. Women with pre-eclampsia were more often first-time mothers, and parity was not accounted for in the statistical models. Four women with prior pre-eclampsia were receiving nifedipine at the time of blood collection, and two participants had chronic hypertension. The potential influence of parity, antihypertensive therapy, and underlying hypertension on immune cell phenotypes cannot be excluded. Samples were not randomized across GEM wells, introducing the potential for batch effects. The plasma cell difference held within every well and after adjustment for well, but about half of the pooled B cell genes did not remain significant after that adjustment. In addition, computational doublet detection was not performed, potentially allowing residual doublets from individual participants to remain in the dataset.

Furthermore, cell–cell communication was inferred from pooled cells without replication at the level of the participant and should be taken as hypothesis-generating. Finally, the clonal interpretation was inferred from immunoglobulin gene expression patterns rather than directly assessed through B cell receptor sequencing.

In conclusion, pre-eclampsia is associated with persistent immune dysregulation in the postpartum period, predominantly involving B cells, raising the possibility of altered antibody production and an underlying autoimmune mechanism. Further studies are needed to characterize B cell phenotypes and autoantibody profiles in women with and without a history of pre-eclampsia.

## Data and code availability

Sequencing data will be deposited in the Gene Expression Omnibus before journal publication. Differential expression results are provided in the Supplementary Tables. Analysis code is available from the corresponding author on request.

## Ethics statement

The study was approved by the Johns Hopkins Medicine Institutional Review Board (IRB00219658). All participants gave written informed consent.

## Acknowledgements

Single-cell libraries were generated by the Single Cell and Functional Genomics group of the Integrated Genomics Core of the Johns Hopkins School of Medicine (RRID:SCR_018669).

## Supplementary material

Supplementary Tables S1–S5 are provided as a separate Excel file. **Table S1**, genes differentially expressed in pooled B cells at FDR < 0.05. **Table S2**, within-subset differential expression results for all seven B cell subsets. **Table S3**, plasma cell numbers and V-segment usage per participant. **Table S4**, GO terms enriched within B cell subsets. **Table S5**, CellChat relative information flow for all pathways.

**Supplementary Figure S1.**
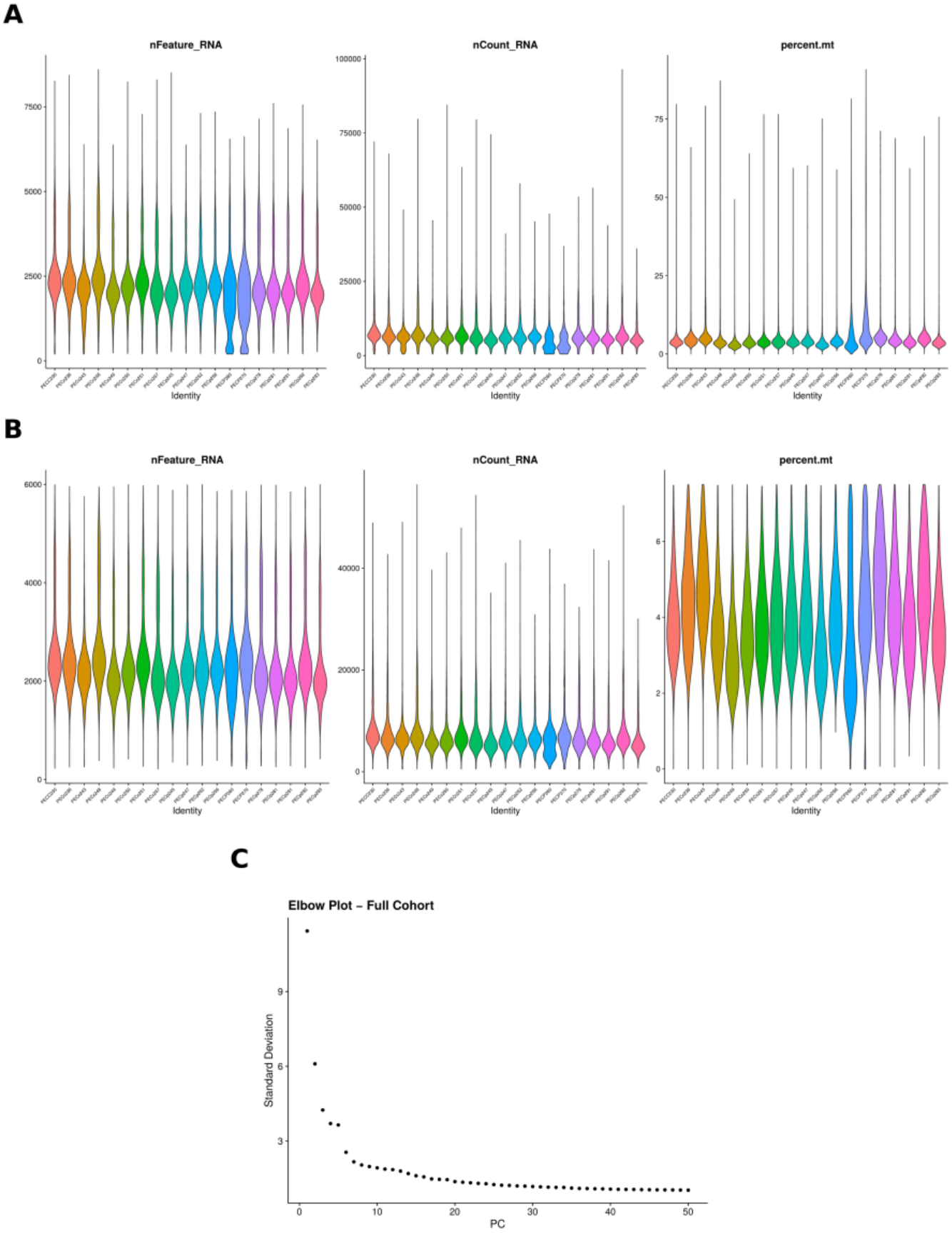
Quality control. Distributions of detected genes, UMI counts and mitochondrial fraction per sample (A) before and (B) after filtering (200–6,000 detected genes, < 7.5% mitochondrial reads). (C) Elbow plot of principal components.

**Supplementary Figure S2.**
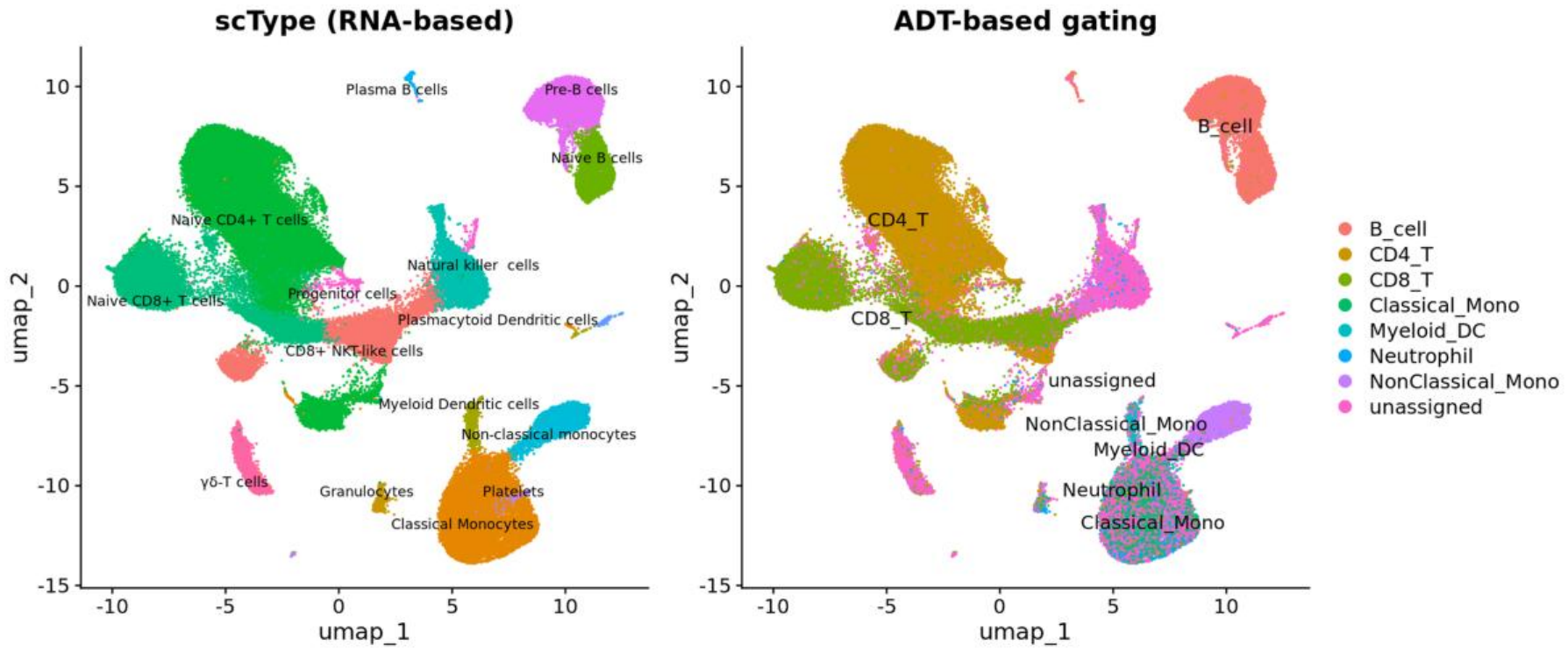
Protein-based and transcriptome-based cell type annotations agree. UMAP of all cells colored by the ADT-derived cell type (left) and by independent scType annotation of the transcriptome (right). scType was used only to check concordance.

**Supplementary Figure S3.**
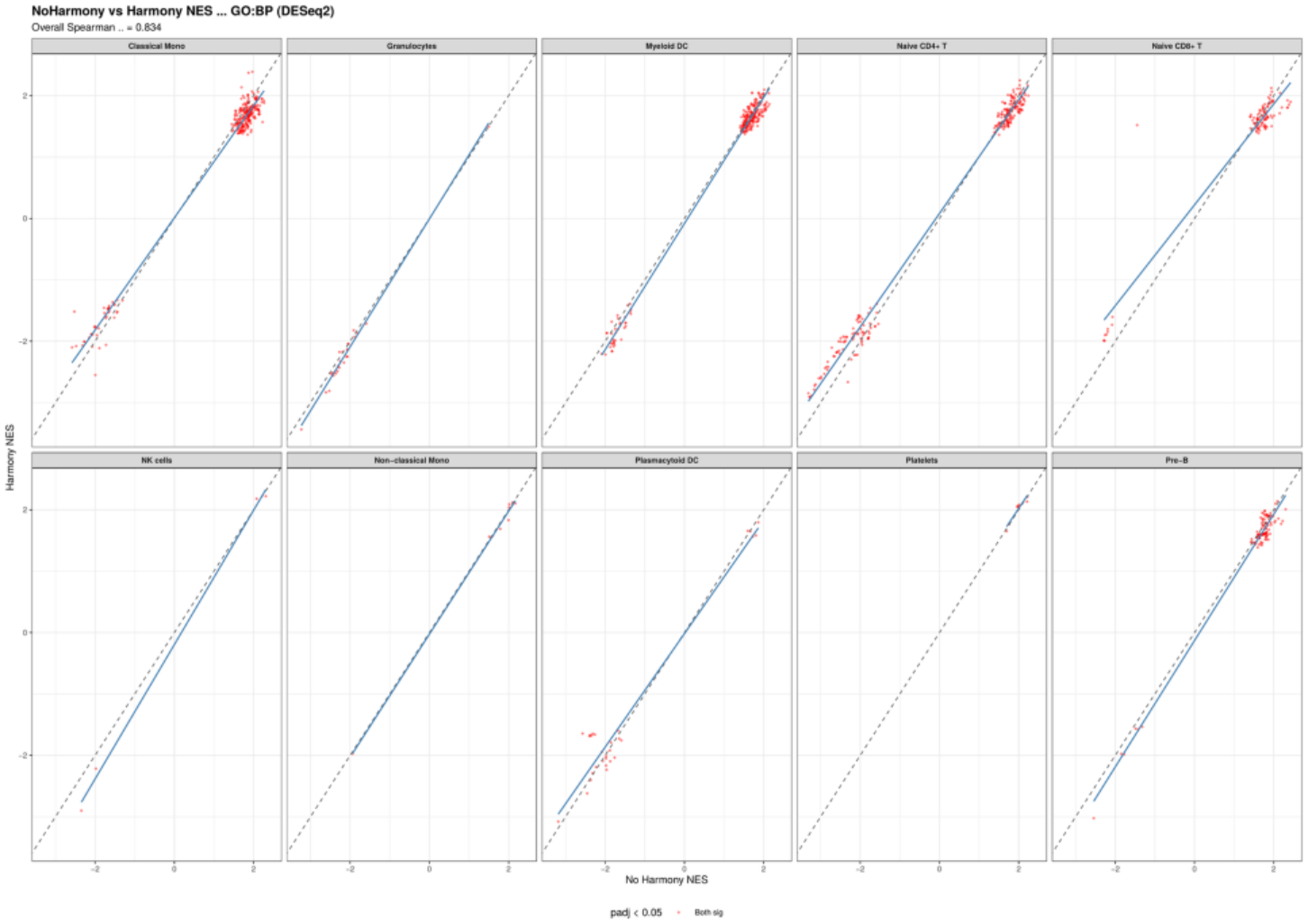
Harmony integration does not change differential expression. DESeq2 log₂ fold changes computed without (x axis) and with (y axis) Harmony integration by GEM well.

**Supplementary Figure S4.**
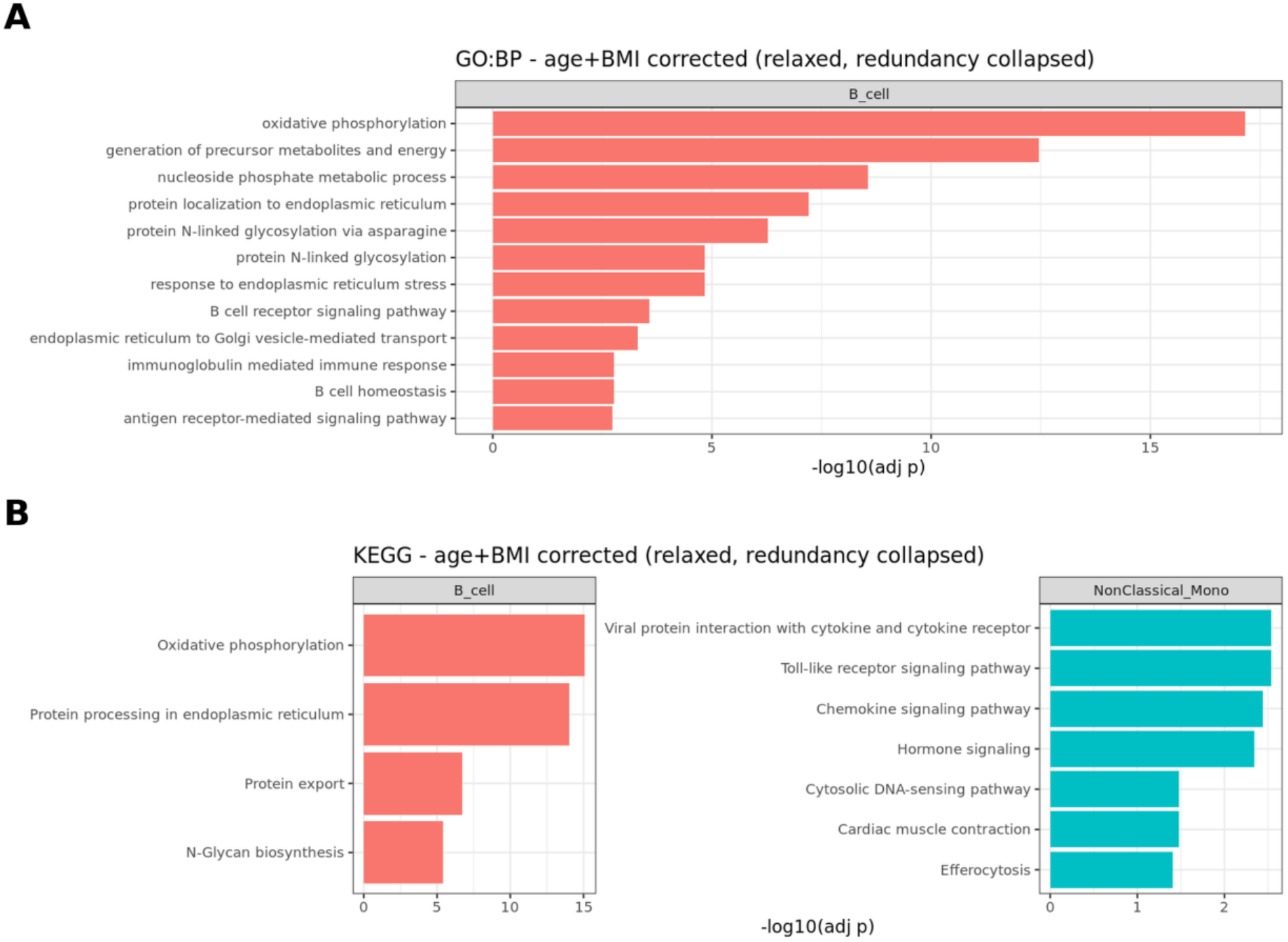
Pathway enrichment at the relaxed threshold. (A) GO Biological Process and (B) KEGG terms per population from genes at nominal p < 0.05, after redundancy filtering.

